# Early-life phenotypic and transcriptomic responses to future environmental conditions in eastern Baltic cod

**DOI:** 10.64898/2026.12.17.774849

**Authors:** Maddi Garate-Olaizola, Alberto Corral-Lopez, Johanna Fröjd, Gunilla Rosenqvist, María Cortázar-Chinarro, Anssi Laurila

## Abstract

Climate change is driving multiple environmental shifts in the oceans, for instance, in temperature and salinity. Early life stages of fish (eggs and larvae) are more sensitive and particularly vulnerable to environmental changes. Eastern Baltic cod is a population of Atlantic cod (*Gadus morhua*) uniquely adapted to the brackish environment of the Baltic Sea. In a fully factorial experiment, we investigated the effects of increasing temperature (from 7 to 10) and lower salinity (from 15 psu to 11 and 7.5 psu) on Eastern Baltic cod yolk-sac larvae, combining phenotyping of hatching, survival, and neutral buoyancy with transcriptomic profiling. We showed that a 3 °C increase in temperature and a 4 - 7.5 psu decrease in salinity from current conditions in the central Baltic Sea (7°C and 15 psu) additively decreased hatching success and larval survival, resulting in complete mortality at the lowest salinity treatment at high temperature. Neutral buoyancy decreased at higher temperatures but increased at lower salinities. Increasing temperature had a greater effect on gene expression than decreasing salinity. The expression level of stress response genes was generally lower at the combination of high temperature and low salinity, suggesting inhibition of the molecular stress response under the combined effect of these stressors. Our integration of phenotypic and molecular analyses suggests that the combined effects of temperature and salinity stress are detrimental to hatching and survival of the eastern Baltic cod larvae, and that climate change poses a conservation threat for the future existence of the eastern Baltic cod.

**Summary statement:** Evidence on how projected future temperature increase and salinity decrease will negatively impact Eastern Baltic cod from early life stages at the individual and molecular levels.

## Introduction

Oceans are currently affected by changes in multiple environmental factors, including pH (Doney et al., 2012), temperature (Cheng et al., 2024; Pan et al., 2025) and salinity (Colombani et al., 2016). These changes are occurring simultaneously and can have a strong impact on marine organisms, reducing their performance and fitness (Crain et al., 2008; Schulte, 2014). For instance, Aquatic organisms have migrated towards suitable environmental conditions to avoid adverse environmental conditions, such as observed in multiple taxa (microbes, zooplankton, salps, Antarctic krill, cephalopods, marine mammals, seabirds, and benthos; Constable et al., 2014) and diverse fish species, such as mackerel (*Scomber scombrus*; Astthorsson et al., 2012), Atlantic Bluefin Tuna (*Thunnus thynnus*; Erauskin-Extramiana et al., 2026), skipjack tuna (*Katsuwonus pelamis*; (Kiyofuji et al., 2019) and some sharks (Lezama-Ochoa et al., 2024) migrating towards higher latitudes to avoid increasing water temperature in their earlier habitat range). However, when there are no viable migratory routes, organisms facing environmental changes must adapt via phenotypic plasticity and/or genetic adaptation, or go extinct (Dirzo et al., 2014; Ficke et al., 2007).

As ectotherms, fish are particularly vulnerable to both acute and chronic increases in temperature (Jutfelt et al., 2024). A moderate chronic warming affects fish physiology, altering biological processes, reproduction, the immune system and ecological interactions, causing other sublethal effects (Jutfelt et al., 2024; Lefevre et al., 2021). Furthermore, fish show species-specific tolerance to salinity. In environments with salinities outside their tolerance range, osmotic stress can disrupt osmoregulation, limit growth, suppress immune function of the fish, and, in severe cases, cause mortality (Agarwal et al., 2024; Shi et al., 2008). These two environmental stressors often occur simultaneously, resulting in additive, antagonistic or synergistic effects on fish natural populations (Crain et al., 2008). Fish embryos have low aerobic capacity and passive osmotic regulation, which makes them vulnerable to warmer waters (Dahlke et al., 2020b; Pörtner et al., 2017) and changes in salinity (Alderdice et al., 1979; Davenport et al., 1981; Govoni and Forward, 2008; Holliday, 1969). However, relatively few studies have focused on the simultaneous effects of thermal and osmotic stress in fish, especially at early life stages (Jin et al., 2017; Ostrowski et al., 2011; Pottier et al., 2026; Yin and Blaxter, 1987), which are particularly susceptible stages (Dahlke et al., 2020a; Holliday, 1969; Przeslawsi et al., 2015).

Here, we studied the combined impact of temperature and salinity changes during early life stages in Eastern Baltic cod (*Gadus morhua;* hereafter *EB* cod). The Baltic Sea is a brackish semi-enclosed young sea in the northeast Atlantic. In its central part (the Baltic Proper), the sea is vertically stratified, having a pronounced thermocline at approximately 30 m and a halocline at approximately 60 m depth (Snoeijs-Leijonmalm and Andrén, 2017). *EB* cod is ecologically and genetically isolated from the Atlantic cod (Andersson L. et al., 2023; Berg et al., 2016; Helmerson et al., 2023; Kraus, 2002) and able to successfully spawn in the brackish environment of the eastern Baltic Sea (Nissling et al., 1998; Nissling and Westin, 1991a, 1991b; Westin and Nissling, 1991). It is adapted to the brackish environment by eggs buoyant under low-salinity conditions, allowing eggs and larvae to develop in the brackish water column without sinking. Neutral buoyancy of *EB* cod eggs is usually at 14-15 psu (Nissling and Westin, 1997) and they develop at 60-80 m depth at 4-6 °C (Hinrichsen et al., 2016; Nissling and Westin, 1997; Snoeijs-Leijonmalm and Andrén, 2017). *EB* cod was heavily exploited by fisheries for several decades, which, together with unfavourable environmental conditions, parasite infestation and reduced food availability led to population collapse by the turn of the millennium and total closure of fisheries in 2019 with no subsequent recovery of the stock (Eero et al., 2015, 2023).

During the last decades, the Baltic Sea has been exposed to a rapid increase in water temperature and freshwater inflow (Kankaanpää et al., 2023; Matthäus and Nausch, 2003; Zalewska et al., 2024), and this trend is expected to continue (Andersson et al., 2015; Meier et al., 2012, 2006). Aquatic organisms, including early life *EB* cod, are predicted to encounter an increasing simultaneous exposure to thermal and osmotic stress, with predicted 2-4 °C warmer conditions, combined with a reduction in salinity of approximately 2 psu by the end of this century (Andersson et al., 2015, Lehmann et al., 2022; H. E. M. Meier et al., 2006; Neumann, 2010; Saraiva et al., 2019). Physiological responses to these environmental challenges can be assessed at the molecular level through transcriptomic responses (Jeffries et al., 2014; Long et al, 2012; Meier et al., 2014; Oomen et al., 2023). Moreover, looking at alterations in the expression of stress-related genes provides valuable information on stress responses to environmental changes and on the molecular pathways involved in the maintenance of homeostasis under stressful conditions (Houde et al., 2019; Murphy et al., 2020; Oomen et al., 2023).

To shed light on the impact of the projected temperature increase and salinity decrease on hatching, survival and buoyancy of *EB* cod larvae, we investigated the impact of chronic 3 °C increase in water temperature (treatments 7 and 10°C) together with a decrease of salinity down to 7.5 psu (treatments 7.5, 11 and 15 psu), and their potential additive effects from egg to yolk-sac stage in a laboratory experiment combining all these temperature and salinity treatments. We hypothesised that additive temperature and salinity stress would increase the mortality of early-life individuals. Furthermore, we gained mechanistic insights at molecular level by quantifying global changes in gene expression associated with thermal and salinity stress in our experimental treatments. We complemented these analyses by quantifying responses in a subset of genes coding well-characterized conserved stress proteins.

## Material and methods

### Collection of broodstock

Parental *EB* cod individuals (n= 157; mean body length (cm) ± SE: 40 ± 0.77, range: 26-64 cm) were captured by trawl in the International Council for the Exploration of the Sea subdivisions (ICES SD) 25, 26 and 28 in February and November 2021 and in February 2022. The fish were brought to Ar Research Station in northern Gotland, Sweden, and kept in two circular tanks with a water volume of 14 m^3^ (3.5 m in diameter), supplied with air-saturated recirculated water (7°C, 17 psu). Each tank was connected to a Recirculating Aquaculture System (RAS) unit with a drum filter, Ultraviolet (UV) filter, biofilter, trickle-filter, protein skimmer and heat exchanger for temperature regulation. Ozone was automatically dozed in the protein skimmer if the Oxidation-Reduction Potential (ORP) values were below 290 mV. Natural seawater was obtained from 35 m below the water surface and filtered by a 0.5 μm particle filter and a UV filter. The salinity was adjusted from 7 psu to 17 psu by using artificial sea salt (Hoss, Fish Salt, Karlslunde, Denmark). The light regime was set using a Philips aquaculture light system, including simulations of dawn and dusk. For one of the tanks, the light regime was set to follow the natural light regime was set to follow the light regime in Visby, Gotland (57°37′44″N 18°18′26″E), while for the other tank the light regime was advanced by approximately three months, such that the seasonal peak in light intensity occurred approximately three months earlier. The fish started to spawn in mid-March (those with the manipulated light regime spawning first) and were allowed to spawn freely. During the experiment (June-August 2022), fish were fed every second day with shrimp *ad libitum*. The study was conducted under permits 212-2021 and 03074-2022 issued by the Ethical Committee on Animal Experiments in Linköping, Sweden.

### Experimental set-up and egg incubation

To investigate hatching, survival and buoyancy of larval *EB* cod under thermal and osmotic stress, we collected eggs daily using floating egg-collecting devices (Ohs et al., 2019) between 9th June and 7th July 2022. Each daily collection was considered as one batch, presumably containing eggs from several females. We checked the quality and development of eggs for each batch, and used only eggs of high quality (high fertilisation rate in the batch and eggs showing correct cell division), similar developmental stage, and < 24h old. In total, we used nine egg batches in the experiment. We incubated triplicates of 50 eggs from each batch in 400 ml glass beakers for 14 days in a fully full factorial design of three salinity levels (7.5, 11 and 15 psu) and two temperature treatments (7 and 10°C). The air and water temperatures were controlled daily. Two-thirds of the water from the beakers was changed every 3-4 days to new water with the corresponding salinity and temperature. Artificial sea salt (Hoss, fish salt, Karlslunde, Denmark) was used to increase the salinity of the filtered (0.5 μm particle filter and UV-filtered) natural brackish seawater. Temperature was controlled by using two separate fridges (Whirlpool AND 2031/2). Salinity and temperature in the beakers were measured with an electronic conductivity meter (WTW Multi 3410 with TetraCon925 ids sensor, WTW Wissenschaftlich-Technische Werkstätten GmbH, Weilheim, Germany). Oxygen content was measured with 0.5 % accuracy using an oxygen probe (WTW FDO® 925 Optical IDS) connected to the conductivity meter.

### Phenotypic data collection: Survival, hatching and buoyancy assessment

We counted and removed dead eggs and hatched larvae at each water change (every 3-4 days). Hatching rate was calculated as the total number of larvae that hatched until the last day of the experiment. Survival was defined as the final number of living larvae on day 14. On this day, ten larvae (or fewer if there were fewer survivors) in each beaker were sedated using 0.05 mg benzocaine/ml water, and their neutral buoyancy was assessed. For this, a series of 400 ml beakers was prepared with water salinity decreasing at 1 psu intervals from 17 to 7psu.

The sedated larvae were placed in the 17 psu beaker for three minutes, after which their position in the beaker (on the bottom or floating) was recorded. After three minutes, or before this time if all larvae sank, we proceeded to assess them in the other beakers with declining salinity (16, 15, 14 psu and so on), until we found the salinity at which each larva did not sink, which was used as a proxy for neutral buoyancy. Ten larvae (fewer if survival was low) from each replicate were photographed from the side under a microscope (NIKON SMZ800NI) to measure body length (from the top lip to the end of the tail) to the nearest 0.01 mm with the image software IC Measure (Version 2.0.0.286).

### Statistical analyses

All statistical analyses were performed in R v4.3. (R Core Team, 2024). Statistical significance was computed using the Anova function with Type II with Satterthwaite’s method Analyses or Type III ANOVA, performed in the *car* package (Fox and Weisberg, 2019). We run post-hoc pairwise comparisons using the *emmeans* package v4.2.3 (Lenth, 2024) based on the fitted models, and with estimated marginal means compared using Tukey-adjusted p-values.

We estimated the hatching rate for each replicate (beaker-specific) and modelled the data using a Generalised Linear Mixed Model (GLMM) with binomial distribution in *glmmTMB* package (Brooks et al., 2017). We modelled hatching rate using salinity, temperature, their interaction, and batch as fixed effects. Replicate within each batch was included as a random factor. We estimated the survival rate for each replicate (beaker-specific) and modelled the data using a GLMM with a binomial distribution and the same factorial structure as for the hatching rate, excluding the interaction from the model for a better fit of the data. We estimated the mean larval neutral buoyancy for each replicate (beaker-specific) and modelled the data using a Linear Model (LM) with normal distribution. We modelled neutral buoyancy using salinity, temperature, and batch as fixed effects.

We estimated the mean larval body length for each replicate (beaker-specific) and modelled the data using a LM with a normal distribution. We modelled body length using salinity, temperature, their interaction and batch as fixed effects. We additionally investigated the effect of length on neutral buoyancy by running a LM with length, temperature, salinity, their interaction and batch as fixed effects.

### RNA extraction, library preparation and sequencing

We collected two larvae in each of the nine batches in each salinity and temperature combination in 0.5 ml Eppendorf tubes with 0.2 ml RNAlater (one larva per tube) and stored them at -20°C until RNA extraction. At the 7.5 psu at 10°C treatment, none of the larvae survived, so it was not included for subsequent RNA sequencing and analyses. Total RNA was extracted using the RNeasy Micro Kit (Qiagen), and RNA integrity was assessed with a Bioanalyzer (Agilent). Unexpectedly, sample preservation did not meet the anticipated standard, resulting in RNA with integrity numbers (RIN) ranging from 4 to 8, indicative of partial degradation. To address this limitation, we employed the SMARTer Stranded Total RNA-Seq Kit v2 – Pico Input Mammalian (Takara Bio), which is optimised for efficient library preparation from partially degraded RNA, following the manufacturer’s instructions. In total, 24 samples were removed from further analysis owing to quality issues or extraction failure. A final equimolar pool consisting of 38 samples was sequenced on a NovaSeq 6000 system using one lane of aS4 flow cell (Illumina) at SciLifeLab Uppsala (Sweden).

### Transcriptome assembly and gene expression quantification

Transcript assembly, quantification and quality control of bulk RNA-seq data were executed with Nextflow v23.04.3 (Di Tommaso et al., 2017) using nf-core/rnaseq v3.12.0 (10.5281/zenodo.1400710) of the nf-core collection of workflows (Ewels et al., 2020). The rnaseq pipeline included steps to i) remove adapters and quality trimming from sequences using cutadapt v3.4 (10.14806/ej.17.1.200) and trimgalore v0.6.7 (https://www.bioinformatics.babraham.ac.uk/projects/trim_galore); ii) alignment of bulk RNA-seq data to the *Gadus morhua* reference genome (BioProject: PRJEB33456; assembly: gadMor3.0) using star v2.7.10a (Dobin et al., 2013) and rsem v1.3.1 (Li & Dewey, 2011); iii) sorting and indexing of alignments using samtools v1.17 (Li et al., 2009); iv) duplicate read marking using picard-tools v3.0 (http://broadinstitute.github.io/picard); and v) transcript assembly and quantification of expression at the gene level using StringTie v2.2.1 (Kovaka et al., 2019).

### Global gene expression analyses

We obtained expression data for 1411 annotated genes in the *G. morhua* reference genome. These genes showed a statistical overrepresentation of genes involved in the regulation of metabolic processes (n = 207, Padj < 0.001); multicellular organismal processes (n = 65, Padj < 0.001); defence responses (n = 41, Padj < 0.001); locomotion (n = 38, Padj < 0.001); and responses to external biotic stimuli (n = 38, Padj = 0.005). We used transcript count matrices normalised by gene length from this dataset as a proxy to assess global differential expression between larvae from treatment combinations. Differentially expressed genes in this dataset were obtained using DESeq2 R package v1.34.0 (Love et al., 2014). Read counts were first filtered based on read count frequency in all samples. Genes with at least ten reads in at least six samples were included in the analysis (n =1212). We used DESeq2 Wald tests with the treatment combination and batch in the design matrix to determine differentially expressed genes (DEGs). Additionally, we implemented log fold shrinkage with the apeglm package v1.8.0 (Zhu et al., 2019), which uses the heavy-tailed Cauchy prior distribution, to account for extra variability that comes from genes with low counts and high dispersion values. DEGs were defined with default values: s-value < 0.005 following false discovery rate (FDR) correction and fold-change > 1. We performed GO enrichment analyses of DEGs using DAVID online functional tool (Sherman et al., 2022), with the list of 1411 genes for which we obtained expression data as the background and defining significantly enriched categories as FDR-adjusted p-value < 0.1.

### Minimum stress response gene expression analyses

Following methods in Oomen et al. (2023), we defined a subset of genes of interest for additional post-hoc expression analyses based on the previously characterised 44 universally conserved stress proteins (minimum stress response, Kültz, 2005). Our dataset contained information for 14 genes with key functions on the minimum stress response: DNA damage repair (2 genes), energy metabolism (2), molecular chaperones (6), and redox regulation (4). We used normalized expression data (TPMs) of these genes to model effects in these set of genes across various temperature and salinity rearing treatments implemented in *EB* cod larvae. To assess overall changes in expression of the minimum stress response, we used a Linear Mixed Model (LMM) with log-transformed expression data of all genes as dependent variable, temperature and salinity and the interaction between these two were included as fixed effects, and gene id and batch as random factors. We assessed expression changes by running similar independent Linear Mixed Models (LMMs) for each gene (without gene id). All models were run in R v4.4.2 (R Core Team, 2024) and RStudio v2024.09.1+394 (Posit team, 2024) using lme4 and lmerTest packages (Bates et al., 2007; Kuznetsova et al., 2017). Model diagnostics showed that residual distributions were roughly normal with no evidence of heteroscedasticity. We obtained post-hoc comparisons of the response between selection line regimes at different levels of other fixed effects in the previous models using the emmeans package (Lenth, 2018). Given multiple testing for independent gene expression models, we defined significance as FDR-adjusted p-values < 0.1.

## Results

### Hatching and survival

In the control treatment (15 psu and 7°C), hatching rate was 35.6 % and larval survival rate was 33.6 % (Fig. 1). Both hatching and survival rates significantly decreased with increasing temperature (p < 0.001 in both cases; Table S1a,b; Fig. 1) as well as with decreasing salinity (p < 0.001 in both cases; respectively; Table S1a,b; Fig. 1). These effects occurred independently and the interaction between temperature and salinity was not significant. Hatching (22 %, p = 0.004) and survival (14 %, p < 0.001) rates at 10°C and 15 psu was much lower than in the control treatment (Fig. 1). Hatching and survival at 10°C – 15 psu were similar to 7°C – 11 psu treatment, where 21 % of the eggs hatched and 16% survived (Fig. 1; Table S2a, b). Hatching at 7.5 psu and 10°C was low (1%), and none of the larvae survived to the end of the experiment (Fig. 1), while in the 7.5 psu and 7°C treatment, 6 % of the eggs hatched and X 3 % of larvae survived. We found significant variation among batches for both hatching and survival (p < 0.001 in both cases; Table S1a, b).

**Figure 1:**
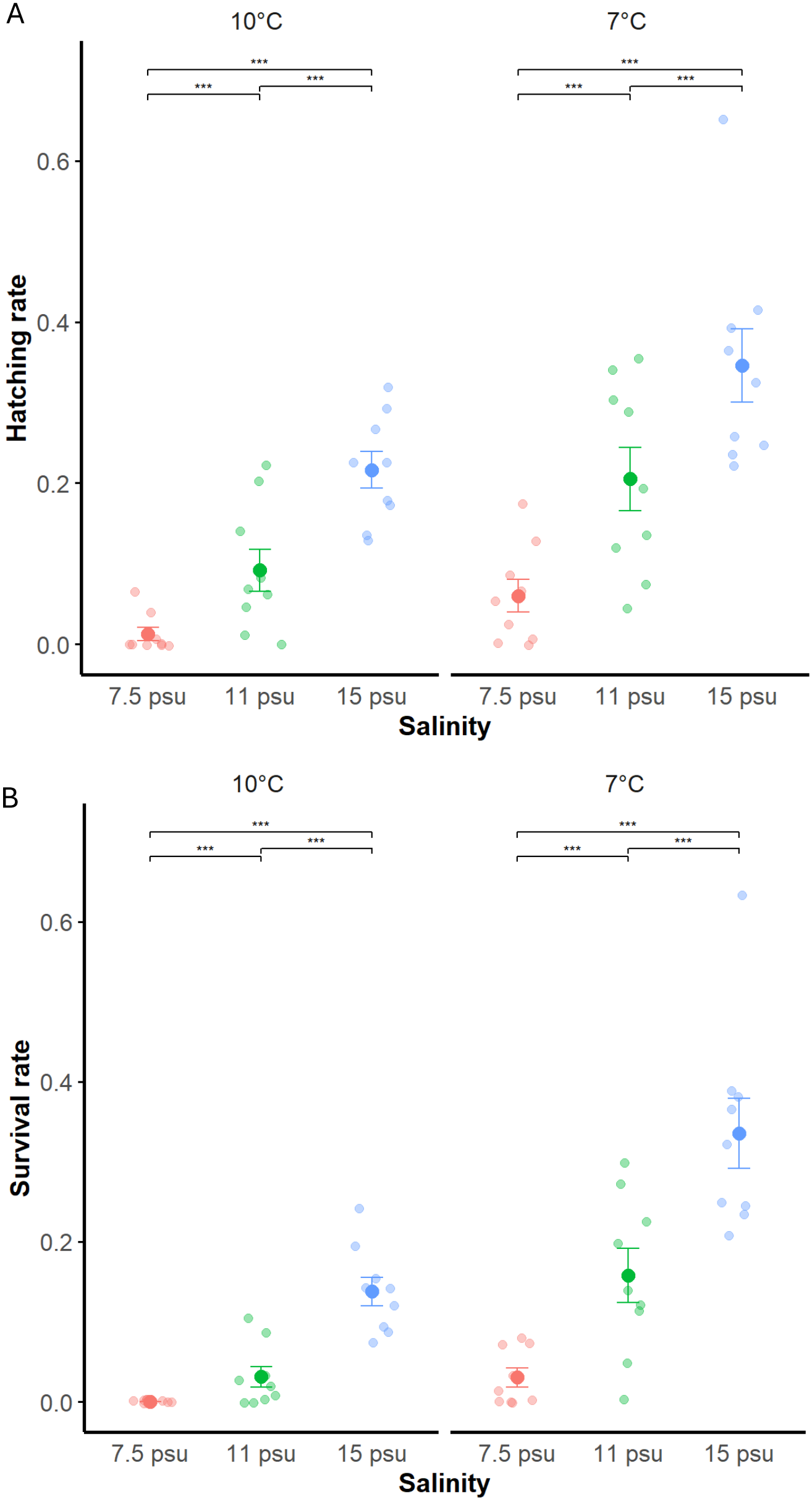
Effects of Increasing Temperature and Decreasing Salinity on Hatching and Survival Success of Eastern Baltic Cod Eggs and Larvae. Mean ± standard error (SE) of A) the proportion of total hatched larvae, and B) the proportion of living larvae on day 16 after egg collection in each salinity treatment (coloured: 15psu in blue, 11psu in green and 7.5 psu in red) and in each temperature treatment. *** denotes p <0.001

### Neutral buoyancy, larval length and their relationship

Larvae hatching at 10°C were significantly less buoyant compared to those that hatched at 7°C (F_1,71_ = 277.55; p < 0.001; Table S3a; Fig. 2a). Larval neutral buoyancy was ∼ 17 psu and not significantly different between salinity treatments at 10°C (Table S3b: Fig. 2A), but larvae became significantly more buoyant as salinity decreased at 7°C (F_2, 71_ = 86.96; p < 0.001; Table S3a, b: Fig. 2A). At 7°C the neutral buoyancy was ∼ 15 psu when incubated at 15 psu, ∼ 14 psu at 11 psu and ∼ 11 psu at 7.5 psu (Fig. 2A).

**Figure 2:**
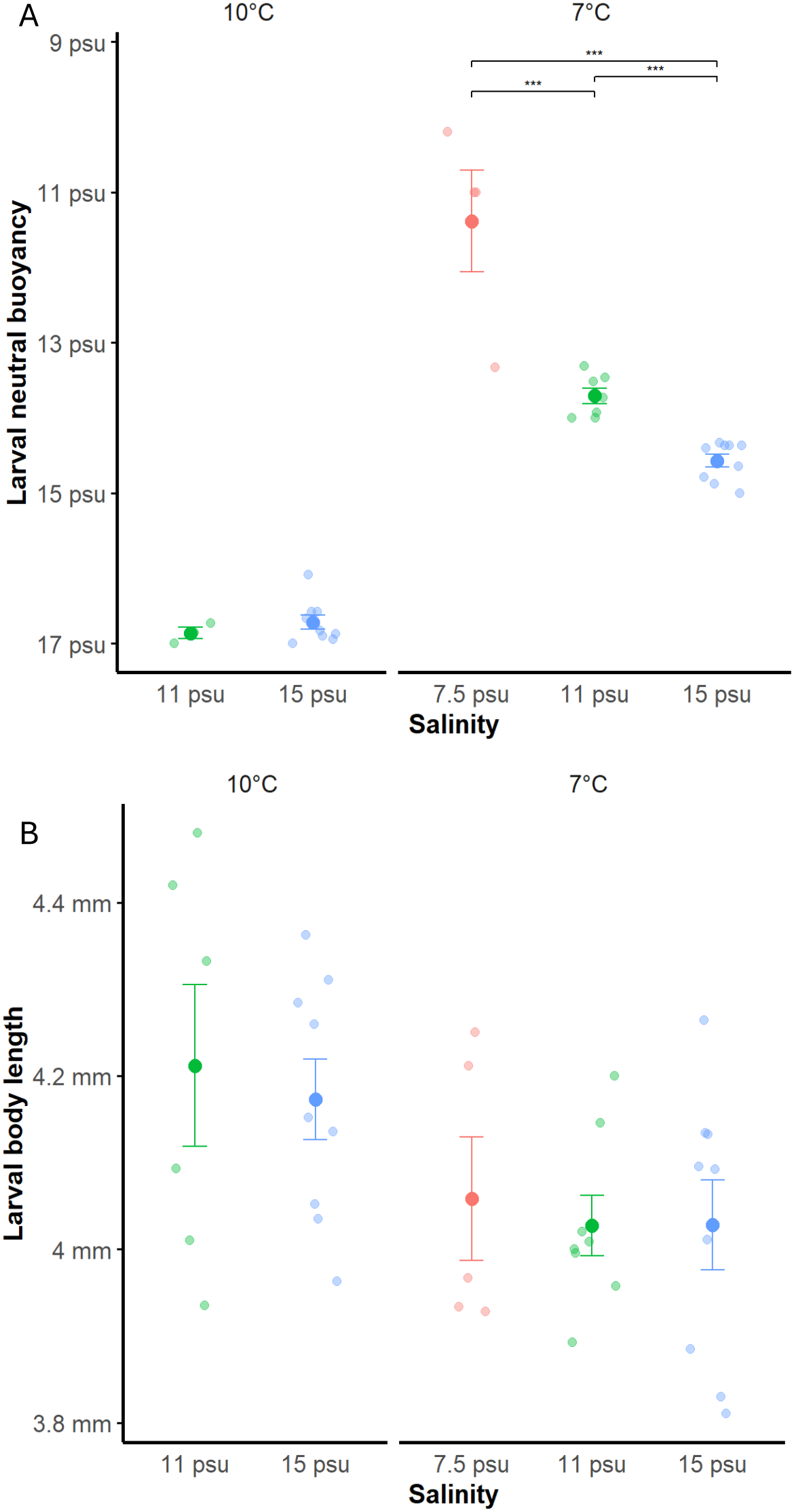
Effect of temperature increase and salinity decrease on larval neutral buoyancy and body length during egg and larval incubation in Eastern Baltic cod. Larval mean ± standard error (SE) of (A) neutral buoyancy, measured as the salinity at which each larva did not sink, and (B) body length on day 16 after being incubated in each salinity treatment (coloured: 15psu in blue, 11psu in green and 7.5 psu in red) and each temperature treatment; red: 10 °C and blue 7°C. There were no surviving larvae for Treatment 7 psu -10°C, therefore, the corresponding column was removed. *** denotes p <0.001

Larvae that hatched at 10°C were significantly larger after the incubation period compared to those hatched at 7°C (F1,87 = 22.79; p < 0.001; Table S4, Fig. 2B). In contrast, no significant differences were observed in larval body length across salinity treatments (F2,87 = 0.56; p = 0.57; Table S4) or in the interaction between temperature and salinity (F2,87 = 0.32; p = 0.57; Table S4). There was significant variation among batches in larval length (F8,87 = 5.98; p < 0.001; Table S4). We found a non-significant negative association between larval neutral buoyancy and body length (p = 0.06), although with a negative trend. When temperature, salinity, their interaction, and batch were included in the model, the negative effect of body length became significant (p = 0.023, Table S5; Fig. S1). The rest of the factors, including temperature: salinity interaction, were also significant (p < 0.001 in all cases), apart from batch (p = 0.13; Table S5).

### Transcriptome analyses

We obtained whole transcriptome profiles from a total of 39 individuals with a minimum of five biological replicates per treatment (7°C – 7.5 psu: five samples; 7°C – 11 psu: eleven samples; 7°C – 15 psu: eleven samples; 10°C – 7.5 psu: no samples; 10°C – 11 psu: five samples; 10°C – 15 psu: seven samples). Principal component analysis (PCA) revealed that temperature was the primary factor explaining variance in gene expression (PC1, 30.2%, Fig. S2). While salinity contributed less to the overall variance captured in the two principal components, larvae reared at 7.5 psu and 7°C displayed a more compact clustering pattern (Fig. S2).

Consistent with the clustering observed in PCA, differential expression analysis using current conditions as the reference level (7°C, 15 psu) revealed a more pronounced shift in the proportion of differentially expressed genes (DEGs) in larvae reared at 10°C, compared to those maintained at 7°C across varying salinities. Specifically, the proportion of up- and down-regulated DEGs at 10°C and 15 psu was 17% and 18%, respectively, contrasting with treatments at 7°C with 11 psu (0.6% and 2.2%) and 7.5 psu (2.0% and 4.8%) (Fig. 3A). Of the 325 DEGs identified in the 10°C treatments, 161 (49%) were shared between the 11 psu and 15 psu salinities, with 56 (17%) and 94 (29%) DEGs unique to 11 psu and 15 psu, respectively (Fig. 3B). In contrast, of the 60 DEGs detected under 7°C rearing conditions, 35 (58%) were unique to the lowest salinity treatment (7.5 psu), while 14 (23%) were shared with the 11 psu treatment. We found more upregulation with increasing temperature and downregulation with decreasing salinity (Fig. 3B).

**Figure 3.**
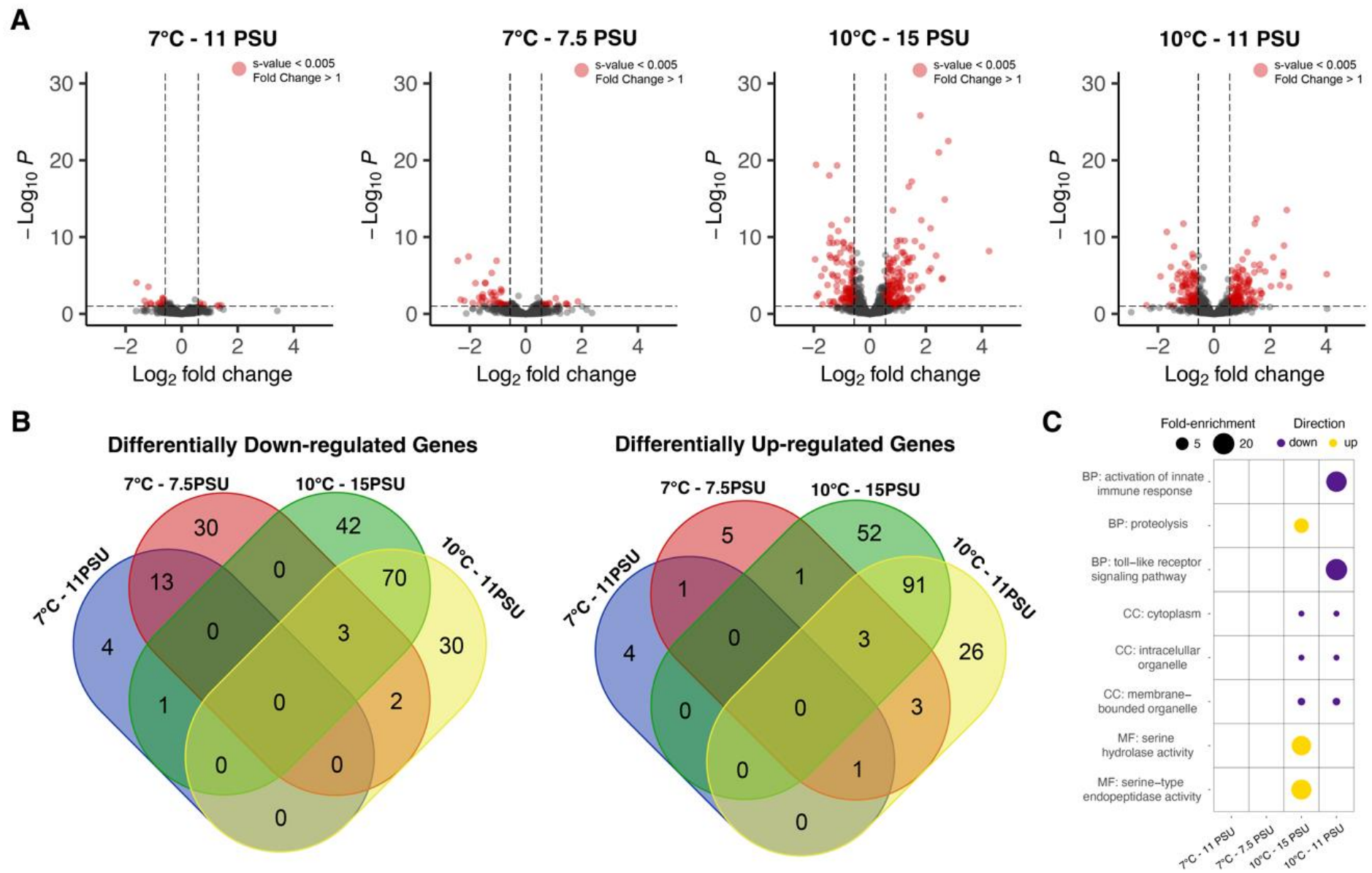
Differential expression analysis of Eastern Baltic cod larvae reared at different temperature and salinity conditions. (a) Volcano plots summarizing gene differential expression for 1212 Atlantic cod genes. In red, differentially expressed genes for rearing treatments at various temperatures and salinity in relation to current Baltic water conditions (7°C – 15 psu). Differential expression was determined by expression changes larger than one-fold (vertical dashed lines), and s-value < 0.005 following false discovery rate correction. (b) Venn diagrams summarizing the number of up-regulated and down-regulated genes for differential expression analyses at each rearing treatment. Overlapping regions indicate genes differentially expressed in more than one comparison. (c) Significantly enriched functional broad categories of biological processes (BP), cellular components (CC) and molecular functions (MF) for lists of up-regulated (yellow) and down-regulated (purple) gene lists obtained from differential expression analyses. Dot size indicates the proportion of up-regulated and down-regulated genes.

Functional characterisation of DEGs indicated a unique down-regulation of immune response genes at 10°C and 11 psu, with significant enrichment for biological processes such as activation of innate immune response and toll-like receptor signalling (Fig. 3C). Additionally, elevated temperatures, regardless of salinity, were associated with down-regulation of genes involved in cytoplasmic and intracellular organelle functions. Meanwhile, proteolysis and serine activity functions were up-regulated uniquely at 10°C with 15 psu salinity (Fig. 3C).

In line with the observed immune response changes in our DEG functional characterisation, we detected significant expression changes in genes associated with stress response proteins. Specifically, statistical analysis of combined data for the 14 genes involved in the minimal stress response revealed a significant interaction effect between temperature and salinity on expression (log2 expression temperature x salinity: SumSq (mean sq) = 6.94 (6.94), F= 12.22, P < 0.001). Post-hoc analyses indicated that expression decreased with reduced salinity (11 psu) at 10°C (log2expression: 10°C 11psu vs 15 psu estimate = -0.51 ± 0.12 SE, t = -4.06, P < 0.001; Fig. 4), but no differences in expression were observed between various salinity rearing conditions at 7°C (log2 expression: 7°C 11psu vs 15 psu estimate = -0.02 ± 0.09 SE, t = 0.24, P = 0.82; 7°C 7.5psu vs 15 psu estimate = -0.06 ± 0.11 SE, t = -0.57, P = 0.82, 7°C 7.5psu vs 11 psu estimate = -0.08 ± 0.11 SE, t = -0.77, P = 0.82; Fig. 4). Individual gene analyses further confirmed these patterns, with six genes (*cs*, *eno1a*, *idh3g*, *dnajc11a*, *hspa1b* and *ppih*) consistently showing similar temperature-salinity interaction effects in our statistical models (Fig. 4).

**Figure 4.**
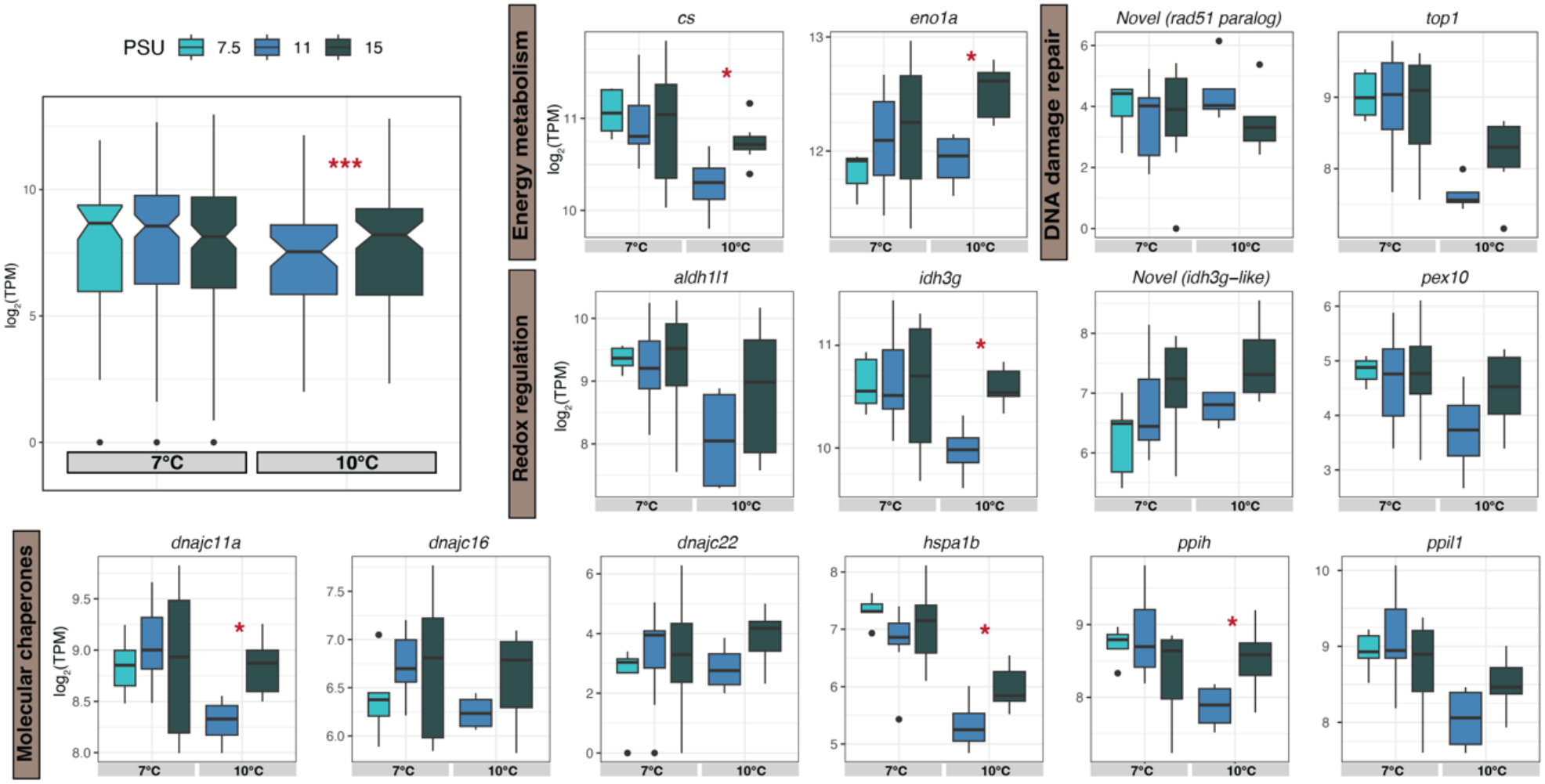
Expression of minimum stress response genes in Eastern Baltic cod larvae. Normalized expression of Baltic cod larvae reared at five different temperature and salinity conditions for combined data on the 14 minimum stress response genes present in our dataset (top left panel), and each gene independently (rest of individual plots grouped by functional categories and gene name on top). Red stars denote significance in post-hoc models assessing the significance of contrasts between salinity conditions independently at the two rearing temperatures (*** P < 0.001, * P fdr adjusted for multiple contrasts < 0.1).

## Discussion

We showed that a 3 °C higher temperature during early *EB* cod egg development decreased hatching rate and larval survival and resulted in less buoyant and larger larvae. Lower incubation salinity during embryonic development was associated with reduced hatching success and larval survival, as well as increased larval buoyancy. Our assessment of the combined effects of temperature and salinity stress indicated additive effects on *EB* cod larval survival, with lower survival under simultaneous thermal and osmotic stress. Indeed, we observed the lowest survival of *EB* cod eggs and larvae under the most extreme experimental conditions (10°C and 7.5 psu temperature-salinity regime). Overall, our differential expression analyses showed 5 times higher number of DEGs under temperature stress (311 unique DEGs) as compared to salinity stress (57 unique DEGs). Functional characterisation of DEGs across temperature and salinity regimes revealed upregulation of genes involved in proteolysis, serine hydrolase activity and serine-type endopeptidase activity under thermal stress, and a down-regulation of genes involved in several cellular components associated in combination with salinity stress, indicating a constrain in fundamental molecular mechanisms associated with thermal stress. Additionally, we found a unique downregulation of immune response genes under high temperature and 11 psu salinity, consistent with a compromised immune system under combined thermal and osmotic stress. Overall, these results highlight the negative impact of climate change-induced increasing temperature and decreasing salinity on early life stages of *EB* cod.

### Phenotypic response: Hatching, survival, neutral buoyancy and body length

Our experimental approach indicated that an increase in temperature during embryonic development was associated with higher egg and larval mortality in *EB* cod, while larvae exhibited greater body size and reduced buoyancy. This concords with studies showing that mortality during fish early life stages increases with incubation temperatures higher than the optimal (Dahlke et al., 2020; Geffen et al., 2006; Nissling, 2004; Oomen et al., 2023; Pörtner & Farrell, 2008; Pörtner & Peck, 2010; Pörtner et al., 2017; Yin & Blaxter, 1987), including observations in Atlantic cod (Bonnet, 1939; Iversen and Danielssen, 1984) and Baltic cod (Nissling, 2004). Mortality at early life stages under thermal stress is associated with low thermal tolerance of fish embryos (Dahlke et al., 2020; Pörtner et al., 2017), often due to the low cardiorespiratory capacity of larvae to sustain the required oxygen supply to the tissues as temperature increases (Dahlke et al., 2020; Pörtner & Farrell, 2008; Pörtner & Peck, 2010; Pörtner et al., 2017), although, there are studies refuting this hypothesis (Ern et al., 2023)and therefore further research is required to conclude whether this is the case for *EB* cod. At higher temperatures, fish eggs and larvae develop faster and have a higher metabolic demand (Geffen et al., 2006; Pepin et al., 1997), forming more bones and muscles in a shorter time (Govoni and Forward, 2008) and depleting their yolk sac faster (Laurel et al., 2021; Pepin et al., 1997). These temperature-dependent processes may produce denser, less buoyant larvae and reduce the time available for larvae to locate food, potentially increasing mortality (Laurel et al., 2021). Our findings suggest that early life stages of *EB* cod are strongly vulnerable to the projected 2–4 °C increase in Baltic Sea temperatures (Andersson et al., 2015; Meier et al., 2012).

Our results show that a reduction in environmental salinity during embryonic development of *EB* cod increased mortality, particularly at the lowest salinity (7.5 psu), while also increasing buoyancy but with no influence on larval body length. Additional studies in this species concordantly indicate mortality and changes in neutral buoyancy with lower salinity (Nissling and Westin, 1991b; Schmidt et al., 2024), with low survival at 7 psu and 10 psu compared to control (17 psu and 15 psu, respectively) and more buoyant larvae when incubated at 7 psu (Schmidt et al., 2024) and 10 psu (Nissling and Vallin, 1996). In agreement with the findings of Nissling and Vallin (1996), we observed no variation in larval body length among salinity treatments, indicating that low salinity does not affect larval growth in *EB* cod. Eggs and yolk-sac larvae are particularly vulnerable to osmotic stress because they lack a functional osmoregulatory system, losing and gaining ions and water passively through the skin (Govoni & Forward, 2008; Holliday, 1969), resulting in limited ability to avoid osmotic stress (Agarwal et al., 2024; Arevalo et al., 2023; Holliday, 1969). In addition, larval fish gain water in a hypo-osmotic environment, resulting in a less dense and more buoyant larva (Govoni & Forward, 2008; Holliday, 1969). The passive water intake of larval fish likely explains the neutral buoyancy variation across different incubation salinities found in our study. Along these lines, our findings show that although becoming more buoyant might not be detrimental, a decrease in environmental salinity, particularly down to 7 psu, may produce osmotic stress, increases mortality.

We found a strong additive negative effect on hatching and survival under the combination of high temperature and low salinity, resulting in 100 % mortality at the lowest salinity treatment (7.5 psu) at 10°C. This agrees with other studies reporting that a combination of two environmental stressors can be detrimental for early life fish (Dahlke et al., 2017; Kim et al., 2015; Pankhurst & Munday, 2011). Our results suggest that the effects of temperature increase and salinity decrease during egg incubation are additive, and their effects must be considered together. The results on changes in neutral buoyancy in response to environmental changes are not conclusive on what will happen under the combined effects, as they show opposite trends in response to temperature increase and salinity decrease. However, these results indicate that neutral buoyancy is sensitive to environmental change. Taken together with the findings on hatching and survival, our results suggest that the combination of higher temperatures and lower salinity associated with climate change may pose a significant future threat to *EB* cod populations.

### Transcriptomic response

An increase in temperature from 7 to10°C during egg incubation induced more global gene expression changes in hatched larvae than a decrease in environmental salinity. The functional enrichment analyses indicated that the genes differentially expressed across the salinity treatments at 7°C were not enriched for any specific functional category. The fact that eggs and yolk-sac larvae lack full osmoregulatory capacities (Alderdice, 1988) may explain why we did not find DEGs enriched for any specific functional category across the salinity treatments at 7°C, while adult cod, with fully developed osmoregulatory capacities (Alderdice, 1988), do show DEG when exposed to different salinity conditions (Małachowicz et al., 2023).

Our results show that thermal stress induced up-regulation in genes involved in proteolysis and catalytic molecular functions (serine hydrolase activity and serine-type endopeptidase activity) at °C – 15 psu treatment, agreeing with previous studies reporting upregulation of genes under thermal stress (Ibarz et al., 2010; Wang et al., 2019). However, we did not observe an up-regulation of genes involved in these processes under combined thermal and osmotic stress (10°C – 11 psu treatment), suggesting that combined stressors can also decrease response patterns (Brasseur et al., 2022). We also found down-regulation of genes involved in the synthesis of cellular components (cytoplasm, intercellular organelles, and membrane-bound organelles) shared with 10°C – 11 psu treatment. Similarly, analyses on Atlantic cod larvae indicate upregulation of genes functionally associated with cellular organisation two days after hatching under thermal stress (Oomen et al. 2023). These molecular responses have been associated with membrane fluidity, protein structure and reaction rates (Jørgensen et al., 2022; Jutfelt et al., 2024; Schmidt-Nielsen, 1997), three fundamental molecular mechanisms influenced by thermal stress (Ern et al., 2023; Jutfelt et al., 2024). In addition, thermal stress has been associated with neural dysfunction (goldfish (*Carassius auratus*) (Friedlander et al., 1976), cardiac dysfunction (winter flounder (*Pseudopleuronectes americanus*); Mendonça & Gamperl, 2010), at organ level, which may ultimately cause mortality (Ern et al., 2023; Jutfelt et al., 2024). Our results suggest that temperature is driving the downregulation we observed in genes involved in the synthesis of cellular components, evidencing that a 3°C increase in temperature induces thermal stress in *EB* cod. These molecular changes, and potentially organ failures, are likely associated with the higher mortality rates we observed at warmer temperatures. Nonetheless, further research is needed to determine the direct link between thermal stress, molecular changes, organ failure and mortality in *EB* cod and other fish (Bowler, 2018; Cossins et al., 1977; Ern et al., 2023; Jutfelt et al., 2024).

Under combined thermal increase and salinity decrease (10°C – 11 psu), we found a unique down-regulation of immune response genes. In line with this result, changes in the expression of genes associated with stress response proteins (energy metabolism, redox regulation, and molecular chaperones) were only detected between salinity treatments under thermal stress (between 10°C – 15 psu and 10°C – 11 psu, see below). Oomen et al. (2023) also reported DEGs related to immune responses under thermal stress in larval Atlantic cod, and a compromise of the immune system induced by thermal stress has been reported in several fish species (Alfonso et al., 2021; Engelsma et al., 2003; Yang et al., 2022), including Atlantic cod (Magnadóttir et al., 1999; Scharsack and Franke, 2022). Furthermore, osmotic stress induces alterations in the immune system in several fish species (Birrer et al., 2012; Jiang et al., 2008; Schmitz et al., 2016), including the negative effects of low salinity (Cuesta et al., 2005; Lu et al., 2022). Immune components are constantly synthesised and degraded, but changes in these rates under stress may compromise the immune system and make organisms more vulnerable to pathogens (Jutfelt et al., 2024; Murphy et al., 2020; Scharsack & Franke, 2022).

The combined stress of thermal increase and salinity decrease further resulted in lower expression of several stress response genes (*cs*, *eno1a*, *idh3g*, *dnajc11a*, *hspa1b* and *ppih*). These genes, associated with energy metabolism (*cs*, *eno1a*), redox regulation (*idh3g*), and molecular chaperones (*dnajc11a*, *hspa1b* and *ppih*), are differentially expressed in other fish species under environmental stress (Basu et al., 2002; Bermejo-Nogales et al., 2014; Eissa and Wang, 2016; Liu et al., 2013; Oomen et al., 2023; Raposo de Magalhães et al., 2021). For instance, Raposo de Magalhães et al. (2021) observed downregulation of *eno1a* under thermal stress in sea bream under different stressors (overcrowding, net handling and hypoxia), and Eissa & Wang (2016) observed a downregulation in *cs* under high CO2, while Bermejo-Nogales et al. (2014) observed an upregulation in *cs* under other thermal and other stress factors (changes in water level, noise and light exposure). Upregulation of heat shock proteins (*hsp*) under thermal and osmotic stress has been reported in several fish species, such as gilthead sea bream (*Sparus aurata*; Bermejo-Nogales et al., 2014), Atlantic cod; Oomen et al., 2023), yellow perch (*Perca flavescens*; Eissa & Wang, 2016) and chinook salmon (*Oncorhynchus tshawytscha*; Palmisano et al., 2000). Additionally, Oomen et al. (2023) and Wang et al. (2019) found upregulation of the *dnaj* homolog subfamily under thermal stress in Atlantic cod larvae and pikeperch, respectively. These contrasting results emphasize the complexity of molecular responses to environmental stress. Our results showing downregulation of these stress-related genes suggest that chronic exposure to low salinity and high temperature was stressful enough for many of the stress responses to shut down. Changes in energy metabolism, redox regulation and molecular chaperones in combination with a compromised immune system, make organisms more vulnerable to pathogens and increase the risk of infection and possibly death (Birrer et al., 2012; Jiang et al., 2008; Scharsack and Franke, 2022). These molecular responses reflect the overall higher mortality in these treatments, highlighting the severity of the combination of thermal and osmotic stress for *EB* cod yolk-sac larvae.

In summary, our results on phenotypic and transcriptomic responses show that high temperature, especially in combination of osmotic stress, can be detrimental for *EB* cod at early life stages. Chronic exposure to high temperature and low salinity acts additively at the onset of independent feeding, downregulating important molecular pathways and stress response genes and resulting in very low survival. Hence, we provide evidence for the projected temperature increase and salinity decrease in the Baltic Sea posing a threat for this ecologically and economically valuable cod population.

## Acknowledgements

We thank Anders Nissling and Lars Vallin for their help, input and advice before and during the experiment, Baltic Waters Foundation for financial and logistic support, the ReCod staff for taking care of the fish and the facilities before and during the experiment and Mattias Siljestam for his help on some of the statistical analyses. Sequencing was performed by the SNPandSEQ Technology Platform in Uppsala. The facility is part of the National Genomics Infrastructure (NGI) Sweden and Science for Life Laboratory. The SNPandSEQ Platform is also supported by the Swedish Research Council and the Knut and Alice Wallenberg Foundation. The computations and data handling were enabled by resources in project UPPMAX 2025/2-184 provided by Uppsala University at UPPMAX.

## Founding sources

This work was supported by Formas (grant 2021-01701 to AL), Zoologiska Stiftelsen (to M.G-O.), Inez Johansson Scholarship (to M.G-O.), a Birgitta Sintring Foundation Scholarship (to A.C-L.), and Baltic Waters Foundation.

## Contributions

Conceptualisation: A.L. and M.C-C.; Data Collection: M.G-O.; Data Curation: M.G-O., A.C-L., M.C-C.; Formal Analysis: M.G-O., A.C-L.; Funding acquisition: A.L., M.G-O., J.F.; Investigation: M.G-O., M. C-C.; Methodology: M.G-O., M.C-C., A.L.; Project administration: M.G-O., M.C-C., A.C-L., A.L.; Resources: J.F., G.R.; Supervision: A.L., M.C-C., G.R.; Validation: A.C-L., J.F., G.R., M.C-C., A.L. Visualisation: M.G-O., A.C-L.; Writing-original draft: M.G-O., A.C-L.; Writing –review and editing: A.C-L., J.F., G. R., M.C-C., A.L.

## Competing interests

The authors have no conflicts of interest to declare.

## Data and resource availability

Data used in this study are available in Figshare in https://doi.org/10.6084/m9.figshare.33394522 (phenotypic data) and https://doi.org/10.6084/m9.figshare.32608620 transcriptomic data, and the RNA sequences are available at the European Bioinformatics Institute (EMBL-EBI) 10.6019/E-MTAB-17912.

## Notes

https://doi.org/10.6084/m9.figshare.33394522

### Competing Interest Statement

The authors have declared no competing interest.

