## Supplementary tables and figures for "Early-life phenotypic and transcriptomic responses to future environmental conditions in eastern Baltic cod"

*Corresponding author: maddi.garate@ebc.uu.se

**Figure S1**: Relationship between larval neutral buoyancy (psu) and the larval body length (mm) in each salinity treatment: yellow: 15 psu; teal: 11 psu and yellow 7.5 psu in the two temperature treatments: 10°C (circles) and 7°C (triangles). Dashed line represents the overall trend.

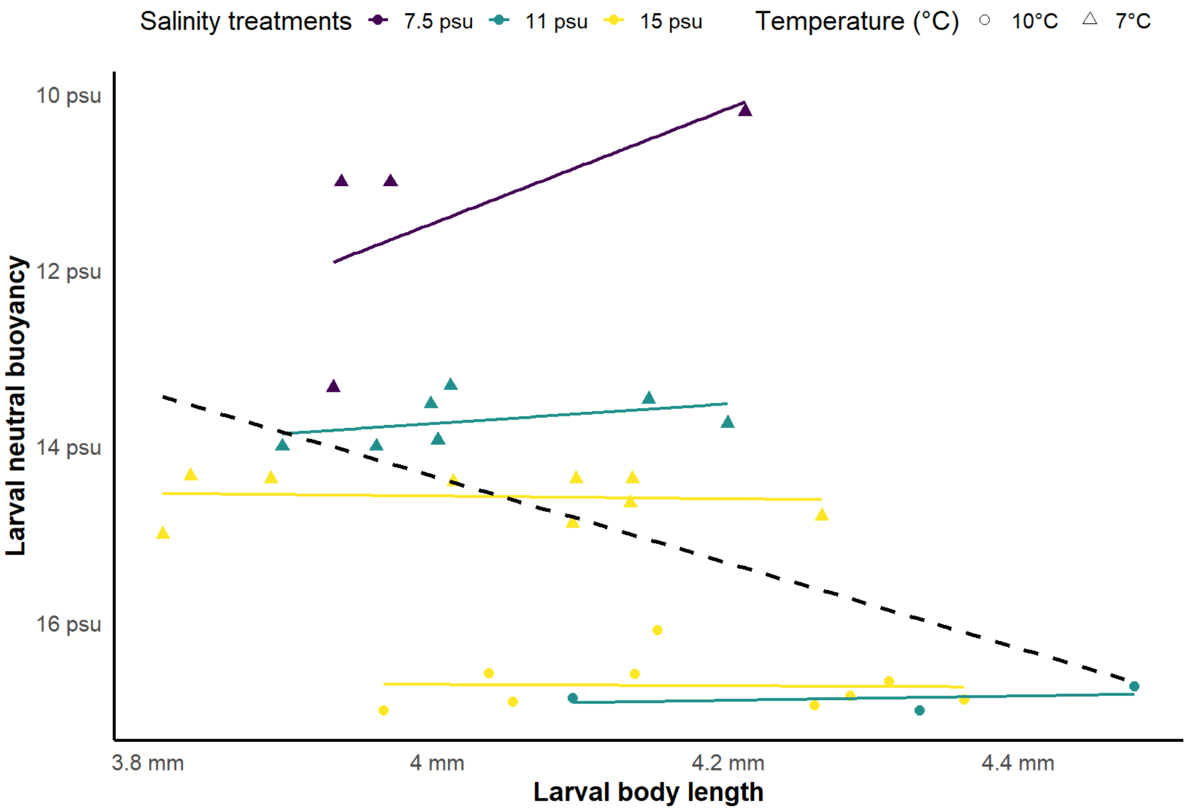

**Figure S2. Principal component analysis of gene expression data**. Scatterplot of values obtained from the two principal components that explained most variance in expression in a principal component analysis performed to 36 Baltic cod larvae samples reared at different temperature and salinity conditions.

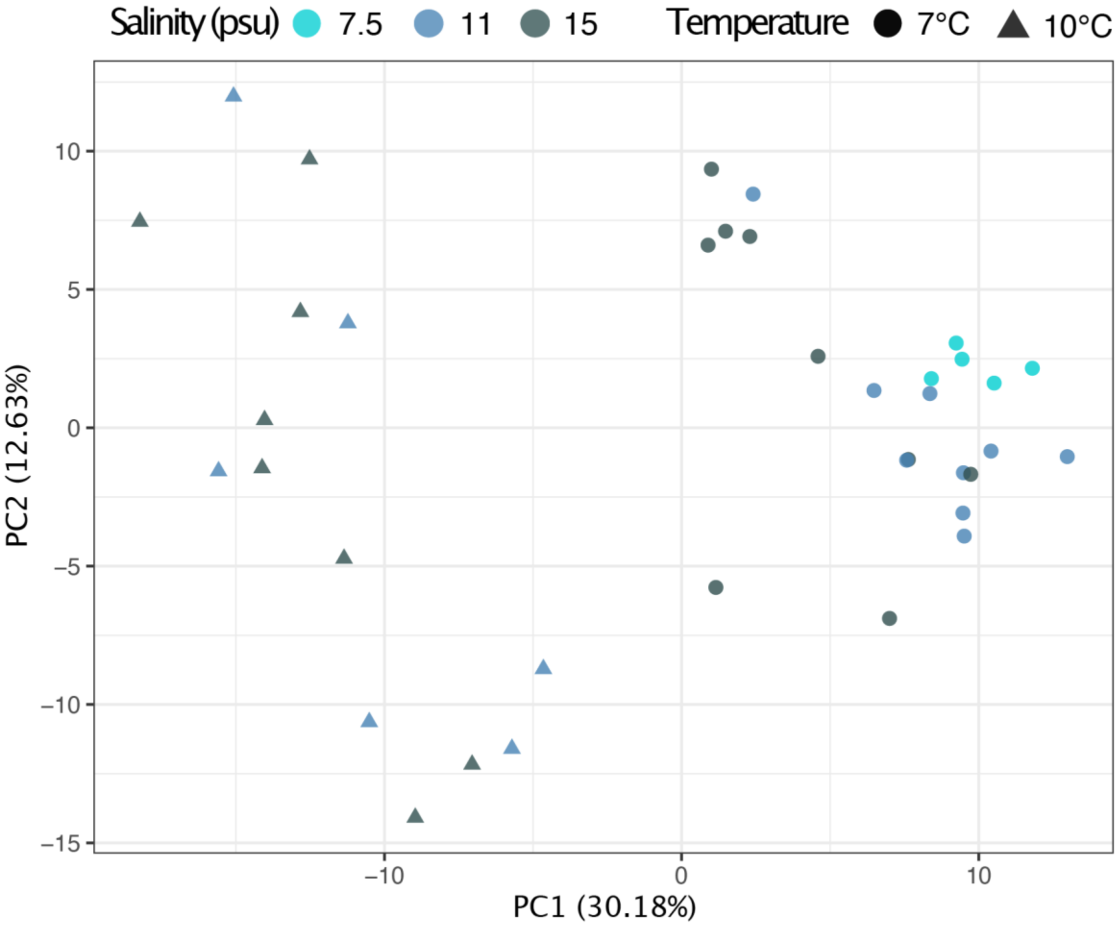

**Table S1**: a) Results of the Generalized Linear Mixed-Effects Model (GLMM) Analysis testing the effect of salinity, temperature, their interaction and batch on hatching, including replicates within a batch as a random factor, and b) Results of the Generalized Linear Mixed-Effects Model Analysis testing the effect of salinity, temperature and batch on survival, including replicates within a batch as a random factor. The table shows the denominator degrees of freedom (NumDF and denDF), F-statistics and P-values correspond to Pr ($> \chi^2$) for the main effect and interactions, marked with * if significant.

a)

| Hatching | | | | |
|---|---|---|---|---|
| | $\chi^2$ | NumDF | DenDF | Pr ($> \chi^2$) |
| Salinity | 52.35 | 2 | 162 | < 0.001 *** |
| Temperature | 9.44 | 1 | 162 | < 0.001 *** |
| Batch | 28.32 | 8 | 162 | < 0.001 *** |
| Salinity:Temperature | 3.42 | 2 | 162 | 0.18 |

b)

| Survival | | | | |
|---|---|---|---|---|
| | $\chi^2$ | NumDF | DenDF | Pr ($> \chi^2$) |
| Salinity | 166.32 | 2 | 162 | < 0.001 *** |
| Temperature | 97.10 | 1 | 162 | < 0.001 *** |
| Batch | 25.25 | 8 | 162 | 0.001 ** |

**Table S2**: a) Results of pairwise post-hoc comparisons for the effects of population and salinity on hatching using estimated marginal means (EMMs), and b) Results of pairwise post-hoc comparisons for the effects of population and salinity on survival using estimated marginal means (EMMs). The table presents the estimated differences (Estimate) between groups, standard errors (SE), test statistics (z.ratio), and adjusted p-values (p-value) based on Tukey’s correction. Significant comparisons ($p < 0.05$) are marked with “*”.

a)

| Treatment 1 | Treatment 2 | Estimate | SE | Df | t.ratio | P value |
| --- | --- | --- | --- | --- | --- | --- |
| 7.5 psu – 10 °C | 11 psu – 10 °C | -2.08 | 0.53 | 130 | -3.90 | **0.002 *** |
| 7.5 psu – 10 °C | 15 psu – 10 °C | -3.10 | 0.52 | 130 | -6.002 | **< 0.001 *** |
| 7.5 psu – 10 °C | 7.5 psu – 7 °C | -1.62 | 0.55 | 130 | -2.94 | **0.04 *** |
| 7.5 psu – 10 °C | 11 psu – 7 °C | -3.03 | 0.52 | 130 | -5.86 | **< 0.001 *** |
| 7.5 psu – 10 °C | 15 psu – 7 °C | -3.77 | 0.51 | 130 | -7.35 | **< 0.001 *** |
| 11 psu – 10 °C | 15 psu – 10 °C | -1.02 | 0.24 | 130 | -4.31 | **< 0.001 *** |
| 11 psu – 10 °C | 7.5 psu – 7 °C | 0.47 | 0.30 | 130 | 1.53 | 0.65 |
| 11 psu – 10 °C | 11 psu – 7 °C | -0.95 | 0.24 | 130 | -4 | **0.002 *** |
| 11 psu – 10 °C | 15 psu – 7 °C | -1.68 | 0.23 | 130 | -7.43 | **< 0.001 *** |
| 15 psu – 10 °C | 7.5 psu – 7 °C | 1.48 | 0.27 | 130 | 5.47 | **< 0.001 *** |
| 15 psu – 10 °C | 11 psu – 7 °C | 0.068 | 0.194 | 130 | 0.35 | 0.999 |
| 15 psu – 10 °C | 15 psu – 7 °C | -0.67 | 0.18 | 130 | 3.69 | **0.004 *** |
| 7.5 psu – 7 °C | 11 psu – 7 °C | -1.41 | 0.27 | 130 | -5.19 | **< 0.001 *** |
| 7.5 psu – 7 °C | 15 psu – 7 °C | -2.15 | 0.26 | 130 | -8.17 | **< 0.001 *** |
| 11 psu – 7 °C | 15 psu – 7 °C | 0.73 | 0.18 | 130 | -4.03 | **0.001 *** |

b)

| Treatment 1 | Treatment 2 | Estimate | SE | Df | t.ratio | P value |
| --- | --- | --- | --- | --- | --- | --- |
| 7.5 psu – 10 °C | 11 psu – 10 °C | -1.952 | 0.32 | 132 | -6.45 | **< 0.001 *** |
| 7.5 psu – 10 °C | 15 psu – 10 °C | -3.12 | 0.29 | 132 | -10.72 | **< 0.001 *** |
| 7.5 psu – 10 °C | 7.5 psu – 7 °C | -1.40 | 0.15 | 132 | -9.48 | **< 0.001 *** |
| 7.5 psu – 10 °C | 11 psu – 7 °C | -3.35 | 0.34 | 132 | -59.88 | **< 0.001 *** |
| 7.5 psu – 10 °C | 15 psu – 7 °C | -4.52 | 0.33 | 132 | -13.51 | **< 0.001 *** |
| 11 psu – 10 °C | 15 psu – 10 °C | -1.17 | 0.15 | 132 | -8.01 | **< 0.001 *** |
| 11 psu – 10 °C | 7.5 psu – 7 °C | 0.56 | 0.33 | 132 | 1.67 | 0.56 |
| 11 psu – 10 °C | 11 psu – 7 °C | -1.40 | 0.15 | 132 | -9.48 | **< 0.001 *** |
| 11 psu – 10 °C | 15 psu – 7 °C | -2.56 | 0.22 | 132 | -11.89 | **< 0.001 *** |
| 15 psu – 10 °C | 7.5 psu – 7 °C | 1.72 | 0.32 | 132 | 5.42 | **< 0.001 *** |
| 15 psu – 10 °C | 11 psu – 7 °C | 0.23 | 0.20 | 132 | -1.15 | 0.86 |
| 15 psu – 10 °C | 15 psu – 7 °C | -1.40 | 0.15 | 132 | -9.48 | **< 0.001 *** |
| 7.5 psu – 7 °C | 11 psu – 7 °C | -1.95 | 0.30 | 132 | -6.46 | **< 0.001 *** |
| 7.5 psu – 7 °C | 15 psu – 7 °C | -3.12 | 0.29 | 132 | -10.71 | **< 0.001 *** |
| 11 psu – 7 °C | 15 psu – 7 °C | -1.17 | 0.15 | 132 | -8.01 | **< 0.001 *** |

**Table S3a**: Results of the Linear Model testing the effect of salinity, temperature and batch on larval neutral buoyancy. The table shows the denominator degrees of freedom (NumDF and denDF), F-statistics and P-values corresponding to Pr (> F) for the main effect and interactions, marked with * if significant.

| | Sum of squares | NumDF | DenDF | F value | Pr (>F) |
|---|---|---|---|---|---|
| Salinity | 57.26 | 2 | 71 | 86.96 | < 0.001 *** |
| Temperature | 91.38 | 1 | 71 | 277.55 | < 0.001 *** |
| Batch | 4.22 | 8 | 71 | 1.60 | 0.14 |

**Table S3b**: Results of pairwise post-hoc comparisons for the effects of population and salinity on neutral buoyancy using estimated marginal means (EMMs). The table presents the estimated differences (Estimate) between groups, standard errors (SE), test statistics (z.ratio), and adjusted p-values (p-value) based on Tukey’s correction. Significant comparisons ($p < 0.05$) are marked with “*”.

| Treatment 1 | Treatment 2 | Estimate | SE | Df | t.ratio | P value |
| --- | --- | --- | --- | --- | --- | --- |
| 11 psu – 10 °C | 15 psu – 10 °C | 0.26 | 0.28 | 70 | 0.93 | 0.89 |
| 11 psu – 10 °C | 7.5 psu – 7 °C | 5.69 | 0.32 | 70 | 18.05 | **< 0.001 ***** |
| 11 psu – 10 °C | 11 psu – 7 °C | 3.24 | 0.28 | 70 | 11.67 | **< 0.001 ***** |
| 11 psu – 10 °C | 15 psu – 7 °C | 2.39 | 0.28 | 70 | 8.68 | **< 0.001 ***** |
| 15 psu – 10 °C | 7.5 psu – 7 °C | 5.43 | 0.23 | 70 | 23.192 | **< 0.001 ***** |
| 15 psu – 10 °C | 11 psu – 7 °C | 2.98 | 0.17 | 70 | 17.86 | **< 0.001 ***** |
| 15 psu – 10 °C | 15 psu – 7 °C | 2.13 | 0.15 | 70 | 13.90 | **< 0.001 ***** |
| 7.5 psu – 7 °C | 11 psu – 7 °C | 2.46 | 0.23 | 70 | 10.65 | **< 0.001 ***** |
| 7.5 psu – 7 °C | 15 psu – 7 °C | 3.31 | 0.23 | 70 | 14.49 | **< 0.001 ***** |
| 11 psu – 7 °C | 15 psu – 7 °C | -85 | 0.16 | 70 | -5.28 | **< 0.001 ***** |

**Table S4**: Results of the Linear Model testing the effect of salinity, temperature, their interaction and batch on larval body length. The table shows the denominator degrees of freedom (NumDF and denDF), F-statistics and P-values corresponding to Pr (> F) for the main effect and interactions, marked with * if significant.

| | Sum of squares | NumDF | DenDF | F value | Pr (> F) |
|---|---|---|---|---|---|
| Salinity | 0.03 | 2 | 87 | 0.56 | 0.57 |
| Temperature | 0.63 | 1 | 87 | 22.79 | < 0.001 *** |
| Batch | 1.33 | 8 | 87 | 5.98 | < 0.001 *** |
| Salinity:temperature | 0.009 | 1 | 87 | 0.32 | 0.57 |

**Table S5**: Results of the Linear Model testing the effect of body length, salinity, temperature, their interaction and batch on neutral buoyancy. The table shows the denominator degrees of freedom (NumDF and denDF), F-statistics and P-values corresponding to Pr (> F) for the main effect and interactions, marked with * if significant.

| | Sum of squares | NumDF | DenDF | F value | Pr (> F) |
|---|---|---|---|---|---|
| Body length | 1.36 | 1 | 69 | 5.06 | 0.028 * |
| Salinity | 57.83 | 2 | 69 | 107.47 | < 0.001 *** |
| Temperature | 82.32 | 1 | 69 | 305.96 | < 0.001 *** |
| Batch | 3.53 | 8 | 69 | 1.64 | 0.13 |
| Salinity:Temperature | 3.81 | 1 | 69 | 14.16 | < 0.001 *** |
